# Transcriptome-wide population genomics of cattle ticks (*Rhipicephalus microplus*) reveals divergence between laboratory and field populations in Uruguay

**DOI:** 10.64898/2026.12.09.772788

**Authors:** Sebastian Miles, Pablo Parodi, Andrés Iriarte, Mariana Rivera-Patron, Analia Rial, Natali Taborda, Gonzalo Menafra, José Manuel Venzal, Alejo Menchaca, Jose Alejandro Chabalgoity, Andrea Rossi

## Abstract

Laboratory colonies of the cattle tick *Rhipicephalus* (*Boophilus*) *microplus* are widely used utilized as foundational matrices for diverse studies including reference genome, acaricide resistance bioassays, vaccine evaluation, among others; yet their genetic representativeness of contemporary field populations remains poorly characterized. Here, we conducted a transcriptome-wide population genomic comparison between 19 field ticks from 11 Uruguayan farms and 11 ticks from the Mozo strain laboratory colony, maintained without acaricide exposure since 1973. Aligning midgut RNA-seq reads to two chromosome-level reference genomes and filtering RNA-editing sites yielded 10,190 high-confidence biallelic SNPs. Our results reveal a severe genetic bottleneck in the laboratory colony, evidenced by a 37% reduction in nucleotide diversity (π = 0.171 vs. 0.270), a halved effective population size (5,679 vs. 12,053), and substantially extended linkage disequilibrium. Furthermore, 24 alleles reached near-fixation exclusively in the laboratory colony; 16 of these clustered within a ∼143-kb region spanning *MTSS2* and *RDRP*, a core RNA interference component, potentially impacting RNA-based control strategies. In the field, we uncovered previously unrecognized genetic substructure (F_ST_ = 0.068) among sampled ticks. The 10,190-SNP population set contained no variant in the nine mapped vaccine-antigen loci, however, a separate relaxed antigen-region call identified variants in several antigens, with Bm86 carrying the largest number of non-editing variants (18 in total; six missense). These findings demonstrate that decades of closed-colony maintenance drive profound genetic divergence. Benchmarking laboratory colonies against field populations is essential to ensure the translational relevance and accuracy of future acaricide and vaccine evaluations.

**Author Summary:** Laboratory colonies are essential to parasite research, but decades of breeding under controlled conditions can make them different from the parasites found on farms. This matters because laboratory studies often guide the development and evaluation of tools to protect livestock. We investigated this issue in the cattle tick Rhipicephalus microplus, a parasite that harms cattle and can transmit disease. We compared ticks collected from 11 farms in Uruguay with ticks from a laboratory colony that has been maintained without exposure to tick-killing chemicals since 1973. By comparing thousands of small differences in their genetic material, we found that the laboratory colony had substantially less genetic diversity than the field-collected ticks. We also found evidence of genetic differences among the field ticks themselves. These results show that a long-established laboratory colony may not fully represent the diversity of tick populations found on farms. We therefore highlight the importance of comparing laboratory colonies with field populations when studying parasites and assessing potential control measures. This approach can help researchers design studies whose findings are more relevant to real-world conditions and guide future work on tick control.

## 1. Introduction

The cattle tick *Rhipicephalus* (*Boophilus*) *microplus* is among the most economically damaging ectoparasites of livestock worldwide [1]. Losses attributable to this species through blood feeding, hide damage and transmission of hemoparasites have been estimated across the Neotropical region at US$ 3240 million per year in Brazil alone, in Mexico U$S 574 million, in Argentina U$S 200 million, in Colombia U$S 168 million [2]. In Uruguay, recent assessments place the annual cost of tick infestations and associated bovine tick fever at approximately US$ 92 million [3]. Collectively, these figures underscore the magnitude of the problem across the region and highlight the critical imperative for robust, sustainable tick control strategies.

Current tick management relies overwhelmingly on synthetic acaricides, as recombinant vaccines targeting the concealed midgut antigen Bm86 have achieved limited field adoption [4]. Laboratory colonies remain the cornerstone of tick research; they not only supply the high-quality biological material required for chromosome-level genome assemblies, such as those derived from the Deutsch F79 and Rmic-2018 isolates, but also serve as the susceptible reference baselines essential for bioassay calibration and acaricide resistance monitoring [5,6]. However, whether colonies maintained under strictly controlled, unexposed conditions for decades accurately preserve the genomic architecture of contemporary field populations remains largely untested for this parasite. This fundamental knowledge gap raises critical concerns regarding the validity of extrapolating laboratory-derived phenotypic and genomic data to complex field dynamics. Work in other arthropod vectors shows that laboratory colonization can drive rapid genetic change through founder effects, inbreeding, drift and adaptation to laboratory environments [7–9]. Laboratory stocks of the brown ear tick (*Rhipicephalus appendiculatus*) differ markedly from Kenyan field populations which show little geographic structuring over hundreds of kilometers [8], while laboratory strains of *Aedes aegypti* retain far less diversity than their source populations [7]. Comparable patterns occur in *Aphis glycines,* the soybean aphid [10]. For *R. microplus*, however, no direct genome-wide comparison between a long-maintained laboratory colony and contemporary field ticks has been published. Such analyses have historically been constrained by the unusually large and repeat-rich *R. microplus* genome, estimated at approximately 7.1 Gb with nearly 70% repetitive DNA [11]. These features complicate short-read mapping, de novo assembly and accurate annotation, while host- and microbiota-derived contamination can further reduce the quality of tick genomic datasets. The recent availability of two chromosome-level assemblies, USDA_Rmic [RefSeq GCF_043290135.1] and BIME_Rmic_1.3 [RefSeq GCF_013339725.1], now makes such analyses feasible.

Whole-genome resequencing remains the gold standard for population genomics but requires high-quality DNA at considerable depth, which is rarely affordable at population scale in non-model organisms. For species with existing transcriptomic resources, RNA-seq offers an alternative route to expressed single-nucleotide variants that directly links each variant to a gene and a predicted consequence [12], although allele frequencies are expression-weighted, only transcribed regions are assayed, and adenosine-to-inosine RNA editing must be detected and excluded before SNP calls can be trusted [12,13]. In this context, RNA-seq provides a valuable approach to better understand tick biology and assess genetic differentiation between laboratory colonies and field populations, with potential implications for the development and evaluation of tick control strategies.

To address this critical knowledge gap, we present a high-resolution, transcriptome-wide population genomic comparison between contemporary field-collected *R. microplus* from Uruguay and the Mozo strain laboratory colony, a susceptible reference strain maintained in absolute reproductive isolation and without acaricide exposure since 1973 [14]. The contrasting histories of the laboratory colony and field populations provide an opportunity to investigate genetic divergence potentially associated with long-term laboratory maintenance and differences in environmental and acaricide exposure. We align the RNAseq data obtained from all 30 samples independently to both available reference assemblies, quantifying how far population-genetic inferences are robust to reference choice, and combine diversity, differentiation, demographic and functional scans to characterize this divergence.

## 2. Results

### 2.1 Species confirmation by barcoding

All 30 libraries produced high-confidence mitochondrial *COI*/*COII* reads matching *R. microplus* with per-sample mean identity of 98.9–99.6% (S1 Table), and no library matched any of the other tick species in the reference panel above background from conserved sequence, with only *A. dubitatum* showing low-confidence mapping (3–577 reads at 87–93% identity). All samples were therefore confirmed as *R. microplus*.

### 2.2 Reference genome assessment

Both used genomes derived from long-standing laboratory colonies. USDA_Rmic (referred as USDA) uses Deutch F79 isolate, maintained in the USA and widely used for genomic work, and as source material for metagenomic and endosymbiont studies. BIME_Rmic_1.3 (referred as BIME) uses the Rmic_2018 isolate which has been used as a reference for gene annotation, sex-chromosome analyses, and comparative genomics in China. On conventional metrics USDA presents as the stronger assembly (Fig. 1A), as it is more contiguous (contig N50 19.96 Mb versus 1.79 Mb) and complete (BUSCO 98.3% versus 95.7%). Under identical STAR two-pass parameters, however, BIME yielded more callable biallelic SNPs (10,190 versus 8,727; Fig. 1B) with a constant Lab-to-Field ratio of 1.72× between assemblies (Fig. 1C), and comparable post-exclusion transition/transversion ratios (2.51 for BIME versus 2.61 for USDA), as well as higher mean unique mapping across the 30 libraries (31.5% versus 22.9%; larger for 19 of 30 samples; Fig. 1D).

**Figure 1.**
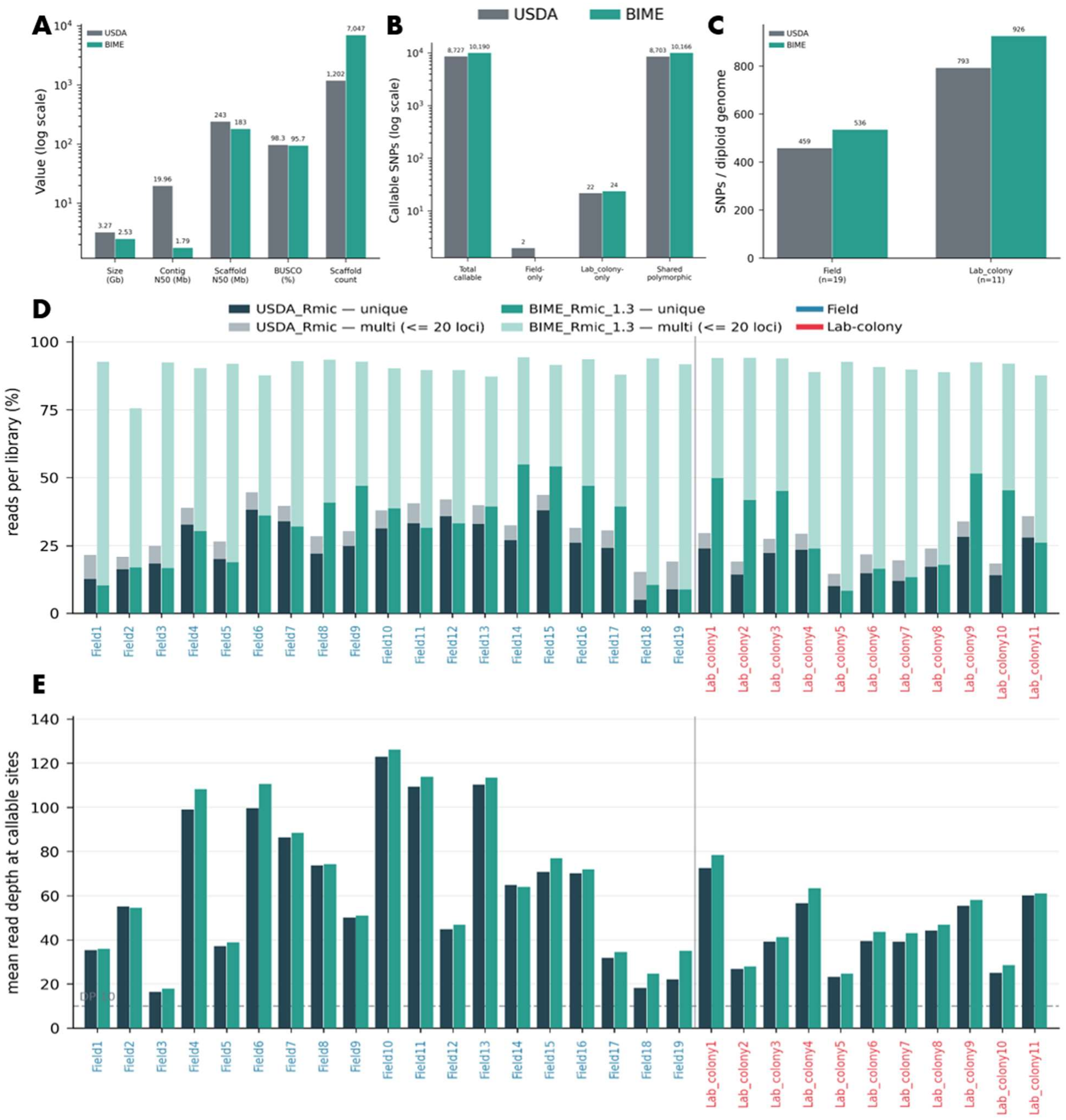
Dual-reference assessment. (A) Assembly quality metrics for USDA (GCF_043290135.1) and BIME (GCF_013339725.1) showing total size, contig N50, scaffold N50, BUSCO completeness and scaffold count. (B) Callable biallelic SNPs per assembly. (C) SNPs per diploid genome. (D) Per-sample mapping to each assembly, with stacked reads for uniquely mapped (solid) and multi-mapped (pale). Bar height is the proportion of reads with a STAR alignment. (E) Per-sample mean read depth at the callable biallelic SNP positions on each assembly.

Total mapping was also higher for BIME (Fig. 1D), exceeding 90% of reads with at least one alignment, whereas USDA showed a multi-mapping rate of 6.5%. This inflation is attributable largely to a single 28,850 bp unplaced scaffold, NW_023609064.1, which carries no annotated motif yet shares a 31-mer with a mean of 72.9% of reads (range 54.5–98.2% across libraries) and absorbs 31.9% of primary alignments as multi-mappers. Because all reads mapping to more than 20 loci are discarded before variant calling, this scaffold contributed no callable SNP to either analysis, and does not inflate any downstream population-genetic estimate. Mean read depth at callable biallelic SNP positions was similar between assemblies (USDA: mean 56.6×, range 16.3–122.8; BIME: mean 60.1×, range 17.8– 126.0; per-sample correlation r = 0.994; Fig. 1E).

As BIME yielded the larger callable SNP set, it was used as the reference for all population-genetic analyses reported below, and every key statistic was additionally reported under USDA coordinates.

### 2.3 Population structure separates laboratory and field ticks and identifies genetic differentiation within field samples

PCA over the 10,190 callable SNPs separated lab-colony and Field along PC1, which captured 20.7% of variance, with a significant population effect confirmed by PERMANOVA (F = 6.4, p = 0.001; Fig. 2A). PC2 (6.7%) resolved two distinct groups of field ticks, designated Field-A (n = 5) and Field-B (n = 14). Pairwise Weir–Cockerham F_ST_ reached 0.068 between the subgroups, and 0.163 and 0.113 between Field-A or Field-B and the lab-colony, respectively (Fig. 2B). Block-jackknife intervals on the subgroup contrast gave Hudson F_ST_ = 0.049 (95% CI 0.048–0.050), excluding zero despite Field-A’s small size. ADMIXTURE at K = 3 recovered the same three components, with 26% of the field sample (5 of 19 ticks) forming a distinct ancestral cluster (Fig. 2C), and a UPGMA tree built from identity-by-state distances placed the lab-colony as a tight monophyletic clade with very short internal branches alongside the two field clades (Fig. 2D). The PC2/ADMIXTURE/UPGMA signal replicated across both reference genomes (Spearman |ρ| = 0.946, p < 0.001) and was independent of mapping depth (Spearman |ρ| = 0.07, p = 0.78). All primary comparisons used pooled Field (n = 19) versus lab-colony (n = 11) owing to the small size of Field-A. The geographic distribution of the collected samples across Uruguay is shown in Fig 2.E.

**Figure 2.**
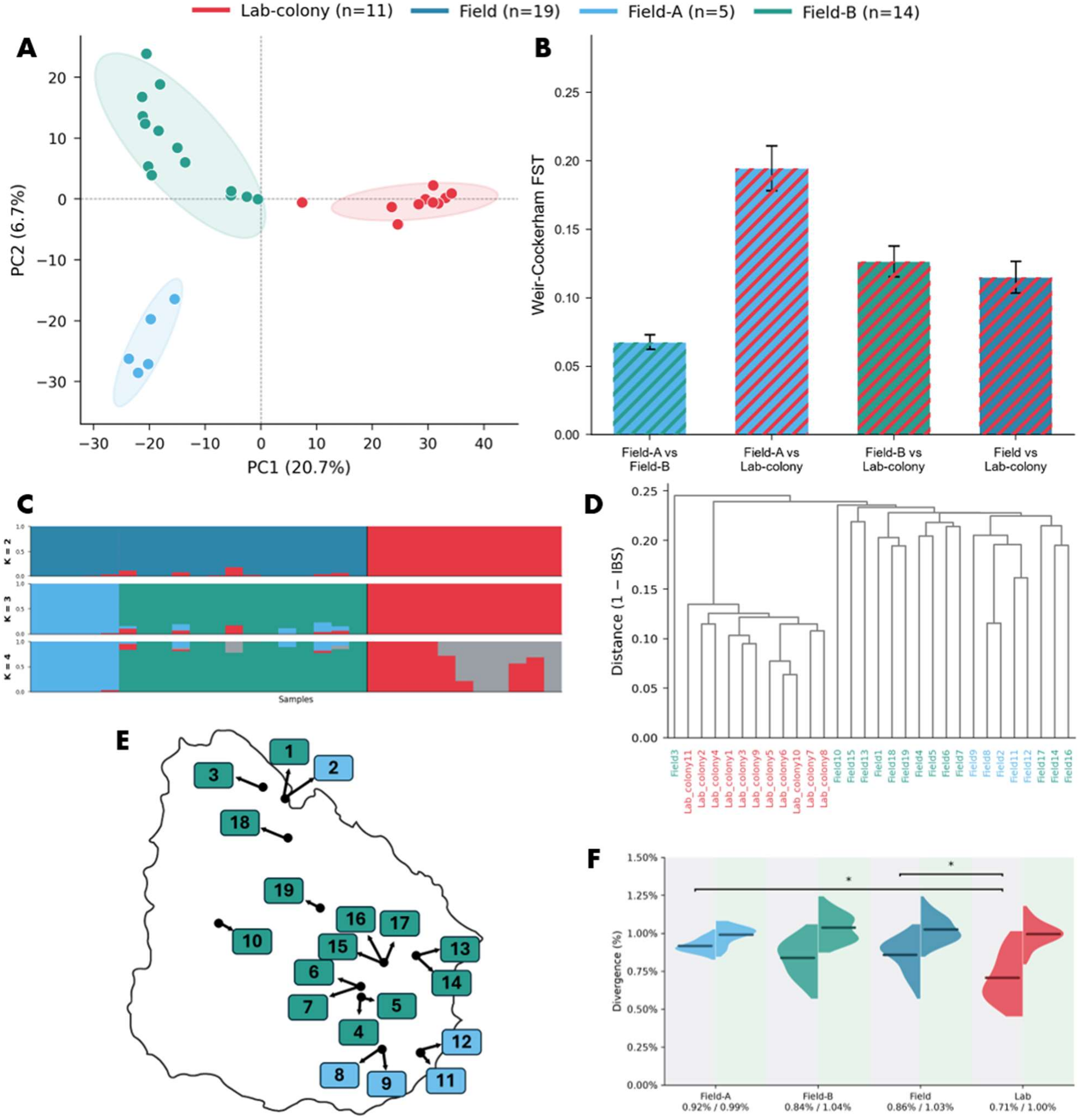
Population structure. (A) PCA of 10,190 biallelic SNPs called against BIME, where PC1 (20.7% of variance) separates lab-colony from Field and PC2 (6.7%) resolves Field-A (n = 5) from Field-B (n = 14). (B) Pairwise Weir–Cockerham F_ST_ with block-jackknife 95% confidence intervals. (C) ADMIXTURE ancestry proportions (K = 2–4), ordered Field-A | Field-B | lab-colony in K=3. (D) UPGMA clustering of identity-by-state distances. (E) Map of Uruguay showing the geographical coordinates of the farms from which each field sample was isolated. (F) Population divergence from references, showing the per-sample divergence against USDA (gray background, left side) and BIME (green background, right side), and statistical differences between populations.

### 2.4 Population-to-reference divergence places the lab-colony closest to the laboratory-derived reference

Mapping every sample independently allowed us to measure how distant each population is from each reference genome. While divergence from BIME was essentially the same for all populations (0.99-1.02%) over the callable transcribed space, the lab-colony showed a significantly lower divergence from USDA than the field ticks (0.71 vs 0.86%), driven by elevated divergence in Field-A (0.92%). However, all four populations were consistently closer to USDA than to BIME (Fig. 2F).

### 2.5 Genetic diversity is strongly reduced within the laboratory colony

Per-site and per-sample heterozygosity were lower in the lab-colony than in Field across all 10,190 polymorphic sites (Fig. 3A, B). Population-level π was 0.171 in the lab-colony against 0.270 in pooled Field, a 37% reduction in nucleotide diversity, with subgroup values of 0.224 for Field-A and 0.269 for Field-B (Fig. 3.C). Of the variable sites among all samples, the colony showed 43.9% monomorphic sites against 4.3% within Field at full sample size (Fig. 3D), and singleton minor alleles accounted for 12.5% of Field sites versus 4.4% within the lab-colony. Lab-colony-fixed sites carried a mean depth of 41.5× and matched both references consistently.

**Figure 3.**
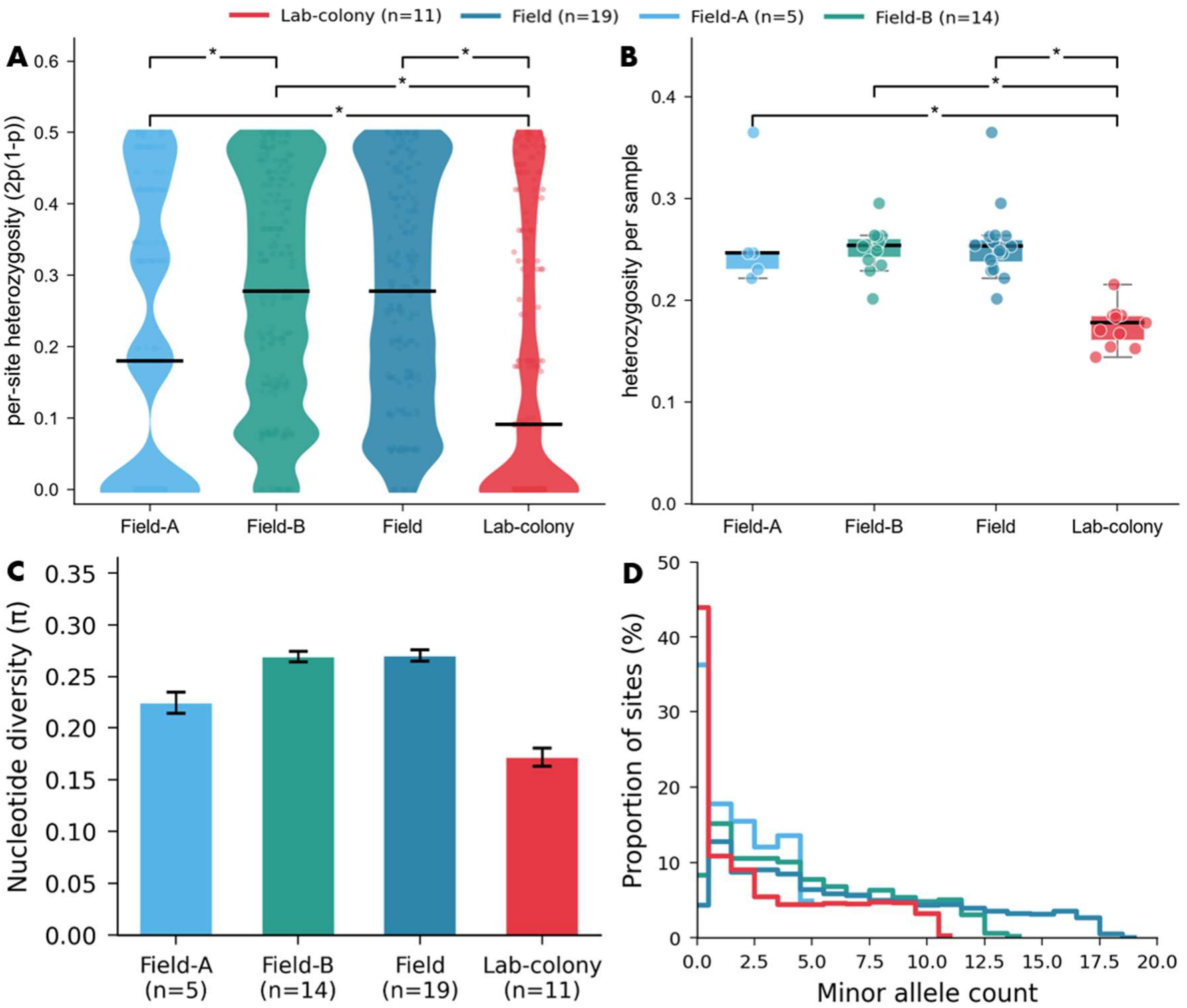
Genetic diversity. Per-site (A) and per-sample (B) heterozygosity for each population is shown, as well as the nucleotide diversity (C). The proportion of variable sites per minor allele count within each population is shown (D).

Rarefaction to equal sample size preserved these contrasts more conservatively: at n = 11, random field subsampling gave 12.2 ± 1.1% monomorphic sites, a 3.6-fold excess that survives full sample-size control. When analyzing the subgroups, Field-A showed an elevated monomorphic value (36.3% at n = 5) relative to the empirical null for five ticks drawn at random from the pooled field population (28.2 ± 2.2%), demonstrating a genuine deficit of segregating sites beyond the small-sample expectation.

### 2.6 Demographic signatures of closed-colony maintenance

Linkage-disequilibrium-based effective population size was ≈ 12,053 in Field and ≈ 5,679 in the lab-colony, a 2.1-fold reduction consistent with drift over 50 years of closed-colony maintenance. Linkage decayed markedly faster in Field, with mean r² at 500 kb of 0.12 versus 0.32 in the lab-colony, and half-decay distance below 50 kb versus beyond 300 kb. Computed over the complete uniquely mappable expressed exon space (41.17 Mb), absolute π was 6.89 × 10⁻⁵ in Field (6.17 × 10⁻⁵ in Field-A; 6.95 × 10⁻⁵ in Field-B) and 4.46 × 10⁻⁵ in the lab-colony, a 1.55-fold reduction concordant with the polymorphic-site ratio. When evaluating π- and θ_W_-based estimators, computed on the per-nucleotide-site scale over the same 41.17 Mb space, gave Ne ≈ 6,730 (π) and ≈ 6,620 (θ_W_) in Field and ≈ 4,360 (π) and ≈ 4,630 (θ_W_) in the lab-colony, reductions of 1.55- and 1.43-fold respectively. These results overall show that Lab-colony carries roughly half the effective population size of the field population, a deficit consistent with a founder bottleneck followed by repeated crashes.

### 2.7 Genome-wide differentiation and the coding-variant landscape

Mean Weir–Cockerham F_ST_ across 9,377 valid sites (excluding 813 callable sites fixed for the same allele in all samples) was 0.115 (median 0.051; Fig. 4A), with 1,078 significant SNPs located in 720 genes by permutation testing (11.5% of sites with valid estimates). A heterozygosity-binned outlier test flagged 76 sites at the 99th percentile, fewer than the ∼102 expected, providing no evidence for outlier enrichment above expectation. In the genome-wide distribution, the fraction of significant sites (Fig. 4B) was indistinguishable between assemblies. Per-gene F_ST_ was strongly concordant between assemblies (Pearson r = 0.860, n = 916 matched genes, p < 0.001) (Fig. 4C), with only 26% of the variance attributable to assembly-specific exon annotation.

**Figure 4.**
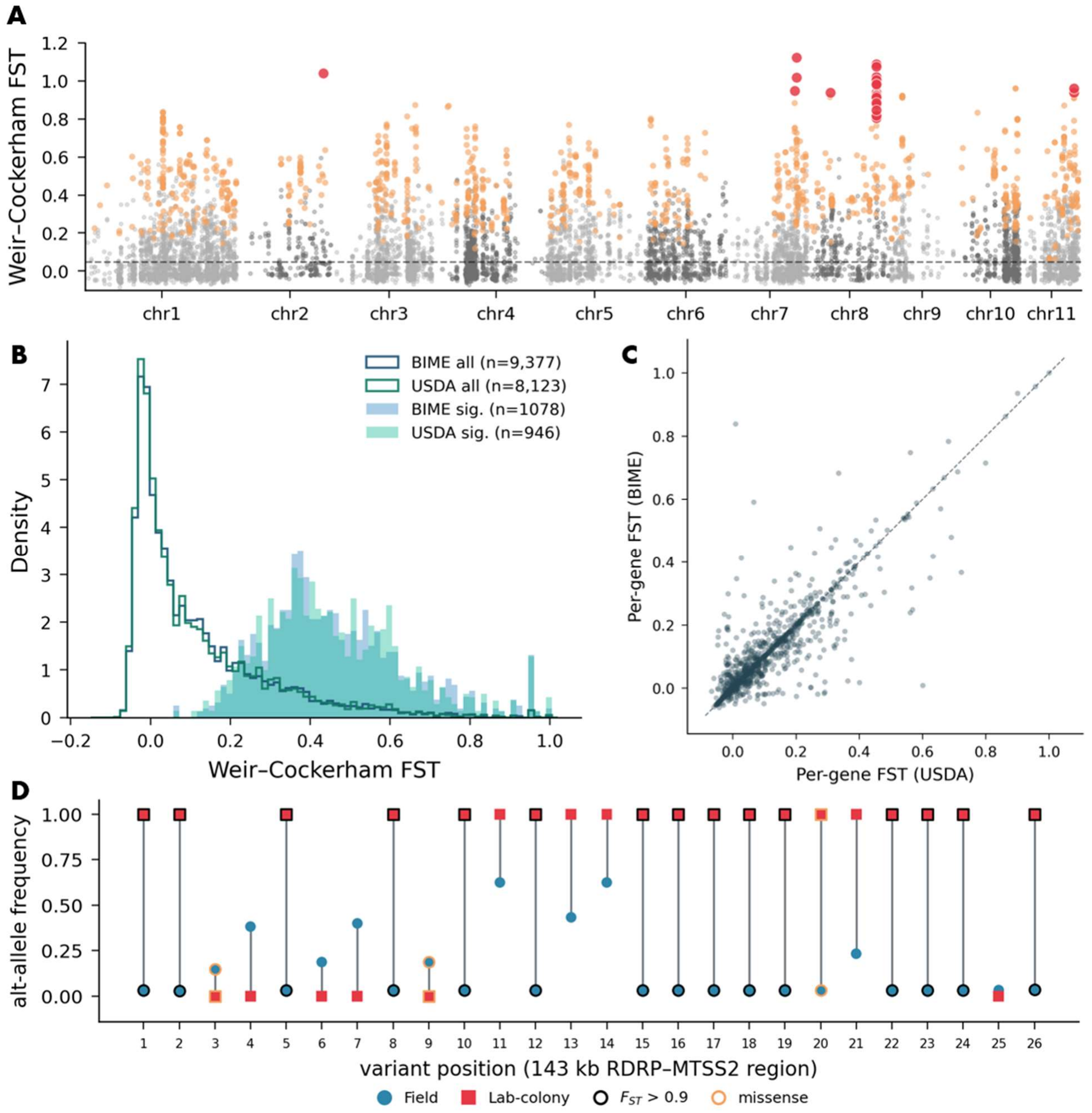
Genome-wide differentiation. (A) Manhattan plot of per-site F_ST_ across the 11 main chromosomes; orange points show F_ST_ significant genes; red points indicate lab-colony-private alleles. (B) Distribution of per-site Weir–Cockerham F_ST_ with the permutation-significant subset shaded, for both assemblies. (C) Concordance of genome-wide F_ST_ distributions between assemblies. (D) Alternative allele frequencies at the 26 *RDRP*–*MTSS2* variant positions for lab-colony (red) and Field (blue); black outlines denote F_ST_ > 0.9, orange outlines denote missense changes.

Of 5,431 genes carrying coding variants, 3,566 had sufficient counts (pN + pS ≥ 3) for the pN/pS test, and 44 of these showed significant deviation from neutrality after BH correction (Table 1), with 38 having elevated ratios (36 above 1) and six reduced values relative to the genome average. Genome-wide pN/pS was 0.26 (7,359 nonsynonymous, 28,245 synonymous). Fifteen of the 44 were simultaneously F_ST_-significant (Table 1). These spanned RNA processing and nuclear transport (*Nup98*– *Nup96*, RNA polymerase II *RPB1*, serine/arginine repetitive matrix protein 1), cytoskeletal organization and intracellular transport (dynein heavy chain, filamin-A, E3 ubiquitin ligase *TTC3*, E3 SUMO ligase *RanBP2*), cell adhesion and structure (collagen α-1(III) chain, PE-PGRS54), metabolism (acetyl-CoA carboxylase), immune modulation (progranulin), and uncharacterized or poorly characterized products (LOC119164208, mucin-5AC-like X1, an uncharacterized staphylococcal-nuclease-like protein, LOC119173809-adjacent ORF, and two further uncharacterized loci). Within this set, nine genes exceed pN/pS = 1, whereas four are strongly purifyingly constrained despite allele-frequency divergence (dynein heavy chain; filamin-A; acetyl-CoA carboxylase; Pol II *RPB1*), with *RanBP2* and *TTC3* being intermediate.

**Table 1.** Genes with significant deviation from neutrality in pN/pS test. 44 genes show a deviation from pN/pS for which the Gene name is shown, as well as the number of pN and pS, the rato pN/pS, the Weir–Cockerham F_ST_ value for each gene (FST_mean_WC), and whether that value is significant (FST_significant, yes/no). The functional classification of each gene was done using InterProScan, and the last two columns show the functional category and the protein domines for each gene.

| Rank | Gene_name | pN | pS | pN/pS | FST_mean_WC | FST_significant | Functional_category | Top_InterPro_domain |
|---|---|---|---|---|---|---|---|---|
| 1 | mucin-5AC-like | 7 | 0 | 7,00 |  |  | Other/Unknown |  |
| 2 | zinc finger protein 622-like | 5 | 0 | 5,00 | -0,0153 | no | DNA/RNA Processing | IPR013087: Zinc finger C2H2-type |
| 3 | calcium-binding protein P-like | 5 | 0 | 5,00 | 0,455 | yes | Signal Transduction | IPR007726: SS18, N-terminal |
| 4 | hormone-sensitive lipase-like | 5 | 0 | 5,00 |  |  | Reproduction/Development |  |
| 5 | Uncharacterized protein | 8 | 1 | 8,00 | 0,1546 | no | DNA/RNA Processing | IPR002562: 3'-5' exonuclease domain |
| 6 | Uncharacterized protein | 7 | 1 | 7,00 | 0,0214 | no | Other/Unknown |  |
| 7 | zinc finger protein 26-like | 7 | 1 | 7,00 |  |  | Other/Unknown |  |
| 8 | Uncharacterized protein | 6 | 1 | 6,00 |  |  | Other/Unknown |  |
| 9 | cell wall protein AWA1-like, transcript variant X2 | 6 | 1 | 6,00 |  |  | Other/Unknown |  |
| 10 | Uncharacterized protein | 6 | 1 | 6,00 |  |  | Other/Unknown |  |
| 11 | DNA ligase 3-like | 6 | 1 | 6,00 |  |  | Other/Unknown |  |
| 12 | rRNA methyltransferase 1, mitochondrial-like | 8 | 2 | 4,00 | 0,1124 | no | Detoxification/Metabolism | IPR013123: RNA 2-O ribose methyltransferase, substrate binding |
| 13 | nucleolar and coiled-body phosphoprotein 1-like | 8 | 2 | 4,00 |  |  | Other/Unknown |  |
| 14 | centrosome-associated protein 350-like, transcript variant X1 | 8 | 2 | 4,00 |  |  | Other/Unknown |  |
| 15 | mastermind-like protein 3 | 7 | 2 | 3,50 |  |  | Other/Unknown |  |
| 16 | protein cramped-like | 7 | 2 | 3,50 |  |  | Other/Unknown |  |
| 17 | microtubule-associated protein futsch-like | 12 | 4 | 3,00 |  |  | Other/Unknown |  |
| 18 | Uncharacterized protein | 9 | 3 | 3,00 | 0,0383 | no | Other/Unknown | IPR032675: Leucine-rich repeat domain superfamily |
| 19 | importin-4-like | 8 | 3 | 2,67 |  |  | Other/Unknown |  |
| 20 | nuclear envelope pore membrane protein POM 121-like | 15 | 6 | 2,50 | -0,0126 | no | Other/Unknown |  |
| 21 | Uncharacterized protein | 10 | 5 | 2,00 | -0,0167 | no | Signal Transduction | IPR051254: Protein Phosphatase 1 Regulatory Subunit 15 |
| 22 | progranulin-like, transcript variant X11 | 13 | 7 | 1,86 | 0,3544 | yes | Other/Unknown | IPR000118: Granulin |
| 23 | serine/arginine repetitive matrix protein 1-like, transcript variant X1 | 11 | 6 | 1,83 | 0,1308 | yes | Proteolysis/Protease | IPR003903: Ubiquitin interacting motif |
| 24 | Uncharacterized protein | 9 | 5 | 1,80 | 0,0732 | no | Other/Unknown | IPR033207: Centriolar coiled-coil protein of 110kDa |
| 25 | Uncharacterized protein | 14 | 8 | 1,75 |  | no | Other/Unknown | IPR002110: Ankyrin repeat |
| 26 | protein argonaute-2-like | 10 | 6 | 1,67 | 0,3378 | no | DNA/RNA Processing | IPR003165: Piwi domain |
| 27 | glycerol-3-phosphate acyltransferase 1, mitochondrial-like, transcript variant X3 | 10 | 6 | 1,67 | 0,0236 | no | Detoxification/Metabolism | IPR022284: Glycerol-3-phosphate O-acyltransferase/Dihydroxyacetone phosphate acyltransferase |
| 28 | mucin-5AC-like, transcript variant X1 | 24 | 15 | 1,60 |  | yes | Structural/Motor | IPR024845: Actin remodeling regulator NHS-like |
| 29 | mucin-19-like | 14 | 9 | 1,56 | 0,0188 | no | Other/Unknown |  |
| 30 | collagen alpha-1(III) chain-like | 12 | 8 | 1,50 | 0,1686 | yes | Structural/Motor | IPR036508: Chitin binding domain superfamily |
| 31 | nuclear pore complex protein Nup98-Nup96-like, transcript variant X2 | 19 | 13 | 1,46 | 0,1542 | yes | Proteolysis/Protease | IPR007230: Nuclear pore complex protein Nup98-Nup96-like, autopeptidase S59 domain |
| 32 | golgin subfamily B member 1-like, transcript variant X1 | 13 | 9 | 1,44 |  |  | Other/Unknown |  |
| 33 | Uncharacterized protein | 29 | 22 | 1,32 | 0,5502 | yes | Other/Unknown | IPR035437: SNase-like, OB-fold superfamily |
| 34 | Uncharacterized protein | 13 | 10 | 1,30 | 0,2566 | yes | Other/Unknown |  |
| 35 | Uncharacterized protein | 15 | 12 | 1,25 |  | no | DNA/RNA Processing | IPR017964: DNA-directed DNA polymerase, family B, conserved site |
| 36 | PE-PGRS family protein PE_PGRS54-like, transcript variant X1 | 36 | 29 | 1,24 |  | yes | Structural/Motor | IPR000782: FAS1 domain |
| 37 | E3 ubiquitin-protein ligase TTC3-like | 16 | 17 | 0,94 | 0,0811 | yes | Proteolysis/Protease | IPR001841: Zinc finger, RING-type |
| 38 | E3 SUMO-protein ligase RanBP2-like | 22 | 25 | 0,88 | 0,211 | yes | Other/Unknown | IPR045255: Ran binding protein RanBP1-like |
| 39 | twitchin-like, transcript variant X2 | 14 | 205 | 0,07 | 0,0274 | no | Signal Transduction | IPR007110: Immunoglobulin-like domain |
| 40 | dynein heavy chain, cytoplasmic-like | 4 | 81 | 0,05 |  | yes | Detoxification/Metabolism | IPR004273: Dynein heavy chain, D6 P-loop domain |
| 41 | filamin-A-like | 3 | 64 | 0,05 |  | yes | Structural/Motor | IPR013783: Immunoglobulin-like fold |
| 42 | acetyl-CoA carboxylase-like | 2 | 66 | 0,03 |  | yes | Detoxification/Metabolism | IPR005479: Carbamoyl phosphate synthase, ATP-binding domain |
| 43 | DNA-directed RNA polymerase II subunit RPB1-like | 1 | 48 | 0,02 |  | yes | DNA/RNA Processing | IPR000684: RNA polymerase II, heptapeptide repeat, eukaryotic |
| 44 | coatomer subunit alpha-like | 0 | 41 | 0,00 | 0,0868 | no | Other/Unknown | IPR036322: WD40-repeat-containing domain superfamily |

### 2.8 Near-fixed divergence at the *RDRP*–*MTSS2* locus

Twenty-four private alleles (frequency > 95% in one population, < 5% in the other) were found exclusively in lab-colony ticks (Fig. 4A). Sixteen clustered within a ∼143 kb region on chromosome 8 (NC_051172.1) spanning two adjacent genes: *RDRP* (LOC119177164; RNA-dependent RNA polymerase 1; InterProScan PF05183 and PTHR23079; GO:0003968, GO:0030422) and the actin-cytoskeleton regulator *MTSS2*-like locus (LOC119177165), with 13 private alleles falling inside *RDRP* and three in *MTSS2*. The remaining eight private alleles lay in seven isolated genes elsewhere (Fig. 4A). Across the 26 variant positions of the 143 kb region, 16 showed per-site F_ST_ exceeding 0.9 (range 0.957– 0.962), with a mean inter-population allele-frequency difference of 0.73. Thirteen of the sixteen private alleles were synonymous, two lay in the 3′ UTR and one was missense (Fig. 4D). Among 2,072 genes with computable F_ST_, *RDRP* ranked 11th by mean F_ST_ (0.687) yet showed the strongest site multiplicity (22 differentiated sites versus 1–4 for higher-ranked genes), and *MTSS2* ranked 10th (FST = 0.715; 4 sites).

### 2.9 Cross-assembly validation

Recomputing private alleles under USDA yielded 22 lab-colony-private plus two Field-private alleles. Cross-mapping resolved that 18 of the 24 BIME lab-colony-private alleles replicated reciprocally, and every non-replicated locus fell into one of two explanations verified at read level: either the counterpart reference itself carries the ‘private’ allele, rendering the polymorphism invisible, or ±1–2 bp orthology uncertainty near indel-differentiated breakpoints prevents alignment. Fourteen of the 22 USDA lab-colony-private alleles fall inside the syntenic *RDRP*–*MTSS2* haplotype block (NC_134710.1:172.20– 172.35 Mb, homologous to chr8:144.43–144.58 Mb). The two USDA-only Field-private alleles (NC_134710.1:177696097 C>T and 177696276 G>A) are adjacent 3′ UTR transitions in LOC119177222, which carries the Field allele within the BIME reference, and were flagged by the A-to-I editing filter (minus-strand T→C signature).

### 2.10 Detoxification and resistance gene families

To determine whether detoxification and resistance gene families show atypical population-genomic signatures, we annotated the full BIME proteome (24,211 proteins) with Pfam domains and assembled a panel of 1,690 detoxification/resistance genes, of which 135 were F_ST_-assayable genes, and 33 (24.4%) were F_ST_ significant, a rate indistinguishable for the genomic background (23.1%). There was no observed enrichment of any family by a callable-site–matched permutation, no family-level differentiation between populations, nor shifted RNA-editing fraction relative to background. When analyzing pN/pS per family, six families show a deviation from the whole-genome background, including ABC transporters (30 assayable of 189 presents in the genome), major facilitator superfamily (13/274), immunoglobulin-like (9/196), haem peroxidase (1/11) and cytochrome-P450 reductase (2/9), all depleted in nonsynonymous variation, whereas chitin-binding/peritrophin (12/140) containing domains were enriched in missense variations.

### 2.11 Vaccine-antigen loci

Nine of the fourteen antigens reported previously as vaccine candidates were successfully mapped to annotated genes: *AQP1* (LOC119188255, aquaporin-9-like), *AQP2* (LOC119161248, annotated aquaporin-10-like), *Bm86* (LOC119171703), chitinase 1 (LOC119178524), a class-conserved *GST* (LOC119170592), MP4 metalloprotease (LOC119164056), RmS-5 (LOC119180890), subolesin (LOC119175104, akirin-2-like) and *VDAC* (LOC119163720). Five could not be analyzed (mitochondrial COX III, multi-copy RmS-1/RmS-11, voraxin without gene model, vitellogenin receptor without recoverable ortholog). Under family-restricted calling the nine loci yielded 57 genomic variants (seven nonsynonymous). Interestingly, the *AQP2* vaccine mRNA (KP406519.1) aligned to LOC119161248 over 99.7% of its length at 97.5–99.1% identity, establishing that the F_ST_ = 0.535 signal applies to the vaccine antigen itself.

*Bm86* carried the largest variant burden (18 variants, nine synonymous with six missense and three in the 3’UTR region). *VDAC* accumulated 13 variants with F_ST_ = 0.263, q = 0.023, with no missenses, indicating significantly differentiation at the *VDAC* and *AQP2* loci (*AQP2*: q = 0.0089; 6 variants, one missenses).

## 3. Discussion

Transcriptome-wide population genomics provides a practical and informative framework for investigating genetic diversity, population structure, and signatures of selection in non-model organisms such as ticks, for which whole-genome sequencing can remain technically demanding and costly. By leveraging expressed regions of the genome, it can enable the discovery of single-nucleotide polymorphisms across thousands of genes, support comparisons among populations, and identify candidate loci potentially associated with host use, environmental adaptation, acaricide exposure, or pathogen interactions. Importantly, transcriptome-based datasets can be generated even when a complete, high-quality reference genome is unavailable, making this strategy valuable for species with large, repetitive, fragmented, or poorly annotated genomes. Here we analyzed and compared the midgut transcriptome between field and lab-maintained ticks.

### 3.1 Lab-colony ticks differ from field collected

The Mozo laboratory strain, maintained under controlled conditions for more than five decades, shows substantial genetic differentiation from contemporary field-collected ticks in Uruguay. Three independent lines of evidence confirm this differences, as i) the nucleotide diversity is 37% lower in the lab-colony (π = 0.171 versus 0.270), ii) monomorphism at variable sites is 3.6-fold higher after rarefaction to equal sample size (43.9% versus 12.2 ± 1.1% at n = 11), and iii) linkage-disequilibrium-based Ne is halved (5,679 versus 12,053), with linkage disequilibrium extending more than sixfold further in the lab-colony (half-decay >300 kb versus <50 kb) (Fig. 3). This diversity deficit is larger than what a steady drift at its present size can explain, as 150 generations would only remove around 1.3% of diversity at Ne = 5,679, whereas 35% has been lost, implying a long-term effective size of ≈ 173 and pointing to one or more severe bottlenecks. The most possible one is a founding event and intermittent crashes during maintenance, rather than uniform drift. In this sense, the lab-colony behaves as a recently and severely bottlenecked population whose diversity is still relaxing towards a new, lower equilibrium. As no common ancestry could be found between the populations to compare both against, the divergence cannot be solely attributed to either the drift and inbreeding of lab-colony ticks, nor the harsh conditions and acaricide exposure of Field ticks. However, because most of the private alleles are lab-colony-specific (Fig. 4D) and the colony forms a tight monophyletic clade with very short internal branches (Fig. 2B), the changes are most likely explained by drift and inbreeding. The pattern mirrors what has been documented for other ticks, such as *R. appendiculatus* [8], as well as other insect’s laboratory colonies like *A. aegypti* [7,41], or *A. glycines* [10]. The practical effect of the differences observed could impact new acaricides or vaccine efficacy trials, as the susceptible reference strain carries only two-thirds of the nucleotide diversity and half the effective population size of the populations it is meant to represent.

One interesting result is the near-fixation of lab-colony-private alleles, with 16 of them clustered in a ∼143 kb window on chromosome 8 spanning *RDRP* and *MTSS2* genes, where 16 of 26 variant positions show per-site F_ST_ above 0.9 and a mean allele-frequency difference of 0.73. *RDRP* is a core component of the RNA interference pathway, which is both the standard functional-genomics tool in ticks [42] and the target of dsRNA-based control strategies [43]. The use of RNAi for tick control, especially in *R. microplus*, has been evaluated as gene silencing [44,45] and in combination of classical vaccines [46], as well as being extensively used for advances in gene discovery and molecular functions [42,47]. If the RNAi pathway efficacy is altered, this might change the sensitivity to RNA-based control strategies. In regards to *MTSS2*, this gene encodes a cytoplasmic I-BAR/WH2-domain protein that links plasma-membrane curvature with actin-cytoskeleton dynamics [48,49], and may contribute to membrane remodeling, endocytic uptake, intracellular vesicle trafficking, and epithelial-cell morphology, which could impact the midgut, and its relationship with feeding and host immune system. However, its specific role in tick midgut physiology remains to be experimentally determined.

Thirteen of the sixteen private alleles found in this cluster of private alleles are synonymous, two lie in the 3′ UTR and only one is missense. This points to either a selection on codon usage [50] or to a linked block carrying predominantly synonymous variants, rather than a signature of positive selection on protein sequence [38]. In addition, changes are not consistent with regulatory divergence, at least in this tissue, as *RDRP* nor *MTSS2* are differentially expressed between populations (data not shown). Evaluating other scenarios of why this cluster of private alleles exist requires phased haplotypes and haplotype-based scans, which cannot be performed with the available data.

Of the 3,566 genes with sufficient coding-variant counts for the pN/pS test, 44 deviated significantly from neutrality, and a STRING analysis was performed using them plus *RDRP* and *MTSS2*. A high confidence interaction hub was identified centered on the nuclear pore, SUMOylation and transcription axis exposed by the interaction of RanBP2, Nup98-Nup96 and the RNA polymerase II RPB1 subunit. Nuclear-pore components have established connections to small non-coding RNA-mediated transposon silencing and PIWI-interaction RNAs (piRNA) in *Drosophila*, where RanBP2/Nup358 are involved in piRNA biogenesis and transposon silencing [51], while the channel nucleoporins Nup54 and Nup58 have independently been shown to be required for piRNA-dependant transposon silencing [52,53]. In addition, Argonaute-2 (Ago2) is the catalytic endonuclease of the *Drosophila* siRNA pathway and mediates target-RNA cleavage within RISC, whereas the Tudor-domain protein ERI-5 recruits RNA-dependant RNA polymerase module to DCR-1 to potentially induce endogenous RNAi in *Caenorhabditis elegans* [54].

Taking all together, if this translates into *R. microplus*, it might suggest convergence on a broader functional axis involving small-RNA-mediated regulation, chromatin silencing, and nuclear transport. The convergence of multiple independently differentiated loci on this functional network raises the possibility that these differences contribute to divergence between lab-colony and field populations, and while the observed missense divergence cannot be assigned to functional effects from population-genomic data alone, the convergence of multiple loci is worthy of functional follow-up.

When we analyze those pN/pS significant genes that also show a high F_ST_, 15 genes are highlighted (Table 1), including a cluster of genes associated with the midgut epithelial interface, where blood digestion, host-derived factors and pathogen colonization intersect, such as Progranulin, which is a secreted glycoprotein whose mammalian homologues participate in wound repair, inflammatory regulation. Also, two different mucin-5AC-like loci, together with a mucin-19-like were identified. Mucins and peritrophin-associated glycoproteins contribute to the extracellular barrier lining tick midguts, including the heavily glycosylated peritrophic matrix (PM), which separates the blood meal from the midgut epithelium and constitutes a physical barrier encountered by blood-borne pathogens during establishment and colonization [55]. The PM is spatially adjacent to the luminal surface of the midgut epithelial cells, where the concealed vaccine antigen Bm86 is expressed as a GPI-anchored membrane glycoprotein [5], and thus, missense and structural divergence at multiple PM components could potentially contribute to differences in vaccine efficacy (see below).

A third cluster points to lipid metabolism, which affects blood feeding, vitellogenesis and host-dependent reproductive cycles in ixodid ticks. This cluster includes Hormone-sensitive lipase involved in the mobilization of stored acylglycerols [56], Acetyl-CoA carboxylase which participates in de novo fatty acid synthesis [57], Glycerol-3-phosphate acyltransferase 1 (mitochondrial) involved in glycerolipid biosynthesis [58].

### 3.2 Cryptic genetic structure among field-collected *R. microplus* ticks in Uruguay

The two field subgroups recovered by PCA, ADMIXTURE and UPGMA show clear genetic differentiation, with Field-A and Field-B comprising 5 and 14 individuals, respectively (1:3). The F_ST_ between Field-A and Field-B of 0.068 (Weir–Cockerham), represents approximately 60% of the F_ST_ separating the entire field sample from the lab-colony isolated over five decades ago. The signal is consistent across reference genomes used (Spearman |ρ| = 0.946), unrelated to mapping depth (Spearman |ρ| = 0.07, p = 0.78), and corroborated by an independent diversity statistic. Field-A monomorphism exceeds the empirical null for five-tick draws from the pooled field population (Fig. 3F), and the three-population f3 statistic (Lab | Field-A, Field-b = 0.0497±0.001) [32] further shows that the lab-colony is not an admixed derivative of the two subgroups, reinforcing that the structure is not an artefact of lab-colony ancestry. Although Neotropical *R. microplus* has been characterized as a single clade with low mitochondrial diversity and continental-scale panmixia [15], our results suggest previously unrecognized genetic substructure among the sampled field ticks. Whether the split reflects herd of origin, acaricide-exposure history, host breed or other factors, it cannot be resolved without a deeper study, with further farm-level metadata. Although the RNA-seq-derived SNP dataset provides evidence of genetic differentiation among the sampled field ticks, it represents only a subset of transcribed genomic regions and was not designed to comprehensively characterize the geographic population structure of *R. microplus* in Uruguay. Broader population genomic analyses based on genomic DNA, together with expanded geographic sampling, will be needed to assess the distribution, stability, and potential biological relevance of the genetic subgroups identified here.

A direct read-to-reference comparison shows an interesting result. The lab-colony ticks are the population most similar to the USDA assembly, which itself descends from a long-maintained lab-colony, isolated in 2001 (Deutsch F79 isolate), however, a much lower divergency is observed between our populations and the BIME assembly, which ticks were isolated near the genome assembly (isolated presumably in 2018, and the genome published in 2020). Also, a divergence gradient can be observed between our populations and USDA, where the lab-colony is the closest (0.71%), and Field-A is the furthest (0.92%), and Field-B (0.84%) sitting between (Fig. 2E). However, this analysis measures sequence distance to a reference, not biological representativeness, and might reflects a closest ancestry between the two lab strains (Mozo and Deustch F79, isolated 28 years apart), than the Uruguayan field ticks (collected in 2025, 24 years after Deutsch F79 isolation), which are known to belong to a single clade present in the Neotropics [15].

### 3.3 Differences in detoxification genes vaccine antigens

The absence of generalized differentiation across detoxification and resistance-associated gene families suggests that population divergence is not driven by uniform changes across these pathways. Acaricide resistance may instead depend on specific variants or mechanisms that are not captured by this family-wide analysis. Importantly, the genetic differences identified in resistance-associated genes cannot be directly linked to acaricide resistance, as susceptibility phenotypes were not included in the present analysis. Integrating genomic variation with independently measured acaricide susceptibility profiles will be necessary to investigate potential associations between genetic variants and resistance under field conditions. However, the contrasting patterns of nonsynonymous variations among gene families suggest selective constraints, with the enrichment of missense variants in chitin binding proteins, raising the possibility of greater variability in structural barriers. Regarding vaccine antigens, amino acid substitutions could potentially affect antibody recognition, which is the main protection correlate in anti-tick vaccines. In a relaxed antigen-region call, Bm86 carried the largest number of non-editing variants (18 in total, including six missense and three in the 3′ UTR region). These variants did not pass the population-genetics callable-site filters, so they could not be tested for field-vs-colony differentiation, and their functional consequences remain unknown. This variation is therefore a candidate for targeted amplicon or DNA resequencing. Similarly, differentiation in AQP2 and VDAC illustrates that population-level genetic divergence does not necessarily imply changes in proteins sequence or antigenicity. In this sense, SNP counts alone are insufficient to prioritize vaccina candidates, but location, predicted consequences of variants, and their conservation across field populations should also be consider. Integrating population genomics with acaricide-susceptibility phenotyping and experimental assessment of antigen recognition could help identify new acaricides targets or vaccine candidates.

### 3.4 Dual-genome reference

Aligning all 30 libraries independently to two chromosome-level assemblies allows us to separate findings that are robust to assembly choice from those that are not. Genome-wide F_ST_ distributions, and proportion of significant sites are indistinguishable between USDA and BIME, and the population-structure signal replicates between them. Per-gene F_ST_ was strongly concordant, and only about a quarter of the variance in single-gene estimates is assembly-specific, reflecting differences in exon annotation, mappability masking and paralog resolution; however, fragmentation of specific genomic regions must still be considered. In this sense, we found that even for non-model tick population genomics, genome-wide inferences travel well between assemblies.

### 3.5 Conclusions

The laboratory tick strain evaluated in this study, maintained under controlled conditions for more than five decades, shows substantial genetic divergence from contemporary field-collected *R. microplus* ticks in Uruguay. Nucleotide diversity is reduced by 37%, linkage-disequilibrium-based effective population size is halved, and 24 lab-colony-private alleles have reached near-fixation, 16 of them within a ∼143 kb window spanning RDRP and MTSS2. In addition to the differentiation between laboratory and field ticks, we identified two genetically distinct field subgroups, providing evidence of cryptic genetic structure within the sampled field populations. Aligning all libraries to two independent chromosome-level assemblies shows that both genome-wide and per-gene inferences are largely robust to reference choice, with the main exception of structurally fragmented regions. In summary, these findings highlight the importance of benchmarking laboratory colonies against contemporary field populations when interpreting acaricide bioassays and evaluating vaccine candidates. Further population-genomic studies, incorporating broader geographic sampling and farm-level metadata, will help clarify the extent and biological significance of genetic differentiation among field ticks.

## 4. Materials and methods

### 4.1 Tick samples

Between December 2025 and February 2026, 19 partially engorged adult female *R. microplus* (15–16 days post-infestation) were manually collected from naturally infested cow (Hereford, Angus, and crossbreeds) across 11 commercial farms in Uruguay. To avoid capturing acute transcriptomic stress responses to xenobiotics, field collections were restricted to herds that had not received acaricide treatments for at least 60 days prior to sampling. Concurrently, 11 partially engorged females of the Mozo laboratory strain, a susceptible reference colony maintained in strict isolation without acaricide exposure since 1973, were collected from experimentally infested naive calves at the *Instituto Nacional de Investigación Agropecuaria* (INIA) research facility (Tacuarembó, Uruguay).

All animal procedures were conducted in strict accordance with animal welfare regulations and were formally approved by the Institutional Animal Care and Use Committee (CEUA) of INIA and Universidad de la República under protocol number INIA.EXP.2023.22 and Exp. No. 311170-000077-24. Upon collection, all ticks were immediately submerged in RNAlater (Invitrogen, Thermo Fisher Scientific, USA) and stored at 4 °C until dissection.

### 4.2 RNA extraction and library preparation

Ticks preserved in RNAlater were incubated in TRIzol (Invitrogen, Thermo Fisher Scientific) for one hour at room temperature, then individually dissected and midgut was collected into 1 mL TRIzol and frozen at −80 °C until further use. Total RNA extraction was performed using a hybrid protocol. Briefly, the aqueous phase was separated following the standard TRIzol chloroform-extraction procedure. Total RNA was subsequently purified from the aqueous phase using the PureLink RNA Mini Kit (Invitrogen, Thermo Fisher Scientific) according to the manufacturer’s spin-column protocol. Total RNA was eluted in 50 µL of RNase- and DNase-free water, quantified using a NanoDrop ND-2000 spectrophotometer (NanoDrop Technologies, Wilmington, DE, USA), and subsequently stored at −80 °C.

Purified RNA samples were loaded into GenTegra-RNA tubes (GenTegra LLC, Pleasanton, CA, USA) and dried completely using a SpeedVac vacuum concentrator at 25 °C for 3 h. The dried samples were shipped at room temperature to Macrogen Inc. (Seoul, South Korea) for next-generation sequencing services. Upon arrival, the dried RNA was rehydrated by Macrogen, and RNA quality and integrity were assessed using an Agilent 2100 Bioanalyzer (Agilent Technologies). RNA samples with RIN ≥ 3 were retained given previous evidence that adapter content depresses tick RIN values without compromising sequencing.

Strand-specific cDNA libraries were prepared with the Illumina TruSeq Stranded Total RNA Library Prep Gold Kit with Ribo-Zero Plus rRNA depletion (Illumina), in fr-firststrand orientation without polyA selection. Libraries were sequenced as paired-end 151 bp reads on an Illumina NovaSeq platform across three batches (batch 1: 10 samples; batch 2: 15 samples; batch 3: 5 samples), with all libraries exceeding 40 M reads.

### 4.3 Reference genomes

Two chromosome-level assemblies served as mapping references: USDA_Rmic (RefSeq GCF_043290135.1; 3.27 Gb; contig N50 19.96 Mb; scaffold N50 243 Mb; BUSCO 98.3%; 1,202 scaffolds) and BIME_Rmic_1.3 (RefSeq GCF_013339725.1; 2.53 Gb; contig N50 1.79 Mb; scaffold N50 183 Mb; BUSCO 95.7%; 7,047 scaffolds), each analyzed with its official RefSeq GFF3 annotation. Both assemblies represent *R. microplus* sensu stricto, and Uruguayan ticks belong to the single (American) clade of this taxon present in the Neotropics [15]. Every population-genetic analysis was run independently against each assembly, and the two sets of results were compared explicitly rather than merged.

### 4.4 Cross-assembly procedures

To evaluate how different transcriptomes obtain using each of the available genomes where, every population-genetic step ran independently per assembly. Private alleles (frequency > 0.95 in one population, < 0.05 in the other, minimum called chromosomes ≥ 10 per population) were computed separately, cross-mapped by BLASTn of the 401-bp flanking window (e-value < 10⁻⁶⁰, single best hit), and orthologous allele frequencies read from the counterpart VCF, with samtools mpileup [16] inspection wherever no call existed so that absence-of-variation was distinguished from reference-allele masking. Per-gene *F_ST_* concordance was assessed by aggregating per-site estimates using version-agnostic RefSeq transcript-ID matching. Syntenic variant comparison between the two assemblies was performed using MUMmer [17], per-gene agreement was summarized by Pearson correlation of mean per-gene *F_ST_* and genome-wide agreement by Kolmogorov–Smirnov comparison of per-site F_ST_ distributions.

### 4.5 Bioinformatic pipeline

Raw FASTQ files were quality-checked with FastQC v0.12.1 and aggregated with MultiQC v1.35 [18]. Adapters and low-quality tails were removed with fastp v1.1.0 [19], contamination was screened with Kraken2 v2.17.1 against the MiniKraken2 database [20], and bovine reads were depleted by alignment with BBMap v38.93 (minid = 0.95) against *Bos taurus* ARS-UCD2.0 (GCF_002263795.3). Cleaned reads were aligned to both references with STAR v2.7.11b [21] in two-pass mode using the respective RefSeq annotations, and BAM files were indexed with SAMtools v1.23 [16].

Post-alignment processing followed GATK v4.6.2.0 RNA-seq best practices [22]: MarkDuplicates, SplitNCigarReads, HaplotypeCaller in GVCF mode partitioned across 50 exon-centric intervals, joint genotyping via GenomicsDBImport plus GenotypeGVCFs, and hard filters of QD > 2.0, FS < 30.0, SOR < 3.0, MQ > 40.0, genotype depth ≥ 8 reads per sample, missingness ≤ 50%, a cluster filter flagging ≥ 3 variant calls within 35 bp, and removal of variants within 3 bp of any RNA-editing site (see below). The per-sample genotype-depth threshold of ≥ 8 reads is the minimum recommended for GATK RNA-seq genotyping and sits well below the median coverage of ∼52× observed at the final callable sites, so it is not a limiting constraint. Reads mapping to more than 20 loci (MAPQ = 0) were discarded before variant calling.

### 4.6 Mitochondrial gene barcoding

To ensure no cryptic tick species among low-mapping libraries, 300,000 host-depleted read pairs per library were aligned with minimap2 [23] against cytochrome c oxidase subunit I and II (*COI*/*COII*) references for twelve tick species occurring in Uruguay or South America (*Rhipicephalus sanguineus*, *R. microplus*, *Amblyomma. sculptum*, *A. dubitatum*, *A. aureolatum*, *A. ovale*, *A. triste*, *A. tigrinum*, *Dermacentor nitens*, *Ixodes fuscipes*; GenBank accessions in S1 Table). Reads with identity above 95% were treated as species-specific matches, and assignment to *R. microplus* additionally required ≥ 98.9% mean per-sample identity.

### 4.7 Mappability masking

Mappability tracks for both assemblies were generated with GenMap [24] using k = 100 and e = 2, and loci scoring below 1.0 (non-uniquely mappable) were excluded from variant calling and all downstream analyses, a conservative choice appropriate for the repeat-rich (∼70%) *R. microplus* genome [11].

### 4.8 RNA-editing detection

A-to-I editing sites were identified with REDItools2 [13] using fr-firststrand orientation, minimum coverage ≥ 10 reads, base quality ≥ 25, mapping quality ≥ 30, and exclusion of sites within 3 bp of known SNPs. Editing candidates were defined as the A→G/T→C transition class and were treated as provisional because matched DNA was not available. Of the 16,786 callable sites, 6,596 were excluded, leaving with 10,190 high confidence biallelic SNPs.

### 4.9 Population-genetic analyses

PCA used covariance-based eigenanalysis implemented in PLINK v1.9 [25,26] on vcftools-filtered genotype matrices [27]. PERMANOVA tested the population effect on Euclidean distances with adonis2 from vegan v2.6-4 (1,000 permutations). ADMIXTURE v1.3.0 was run at K = 2–4 with five-fold cross-validation on LD-pruned markers [28]. Per-site Weir–Cockerham F_ST_ [29] was computed in vcftools [27] for Field (n = 19) versus lab-colony (n = 11). Per-gene F_ST_ as the mean of per-site estimates over gene coordinates, and significance assessed with 1,000 label permutations rarefying Field to n = 11 each iteration, with multiple-testing correction by Benjamini–Hochberg [30]. Sites with population-specific minor allele count below two were excluded. Hudson’s block-jackknife estimator provided pairwise F_ST_ with 95% confidence intervals over the 11 main chromosomes.

Because monomorphism fractions rise mechanically with smaller n, all within-population diversity comparisons were additionally rarefied to common sample size (n = 5, 8, 10 and 11; 500 subsamples each) [31], and the Field-A monomorphism excess was tested against the empirical distribution of five-tick draws from the pooled field population (2,000 replicates). Three-population f3 statistics [32] evaluated whether the lab-colony could be modelled as an admixed descendant of the two field subgroups.

### 4.10 Population-to-reference divergence

To quantify how closely each population resembles the references, per-base divergence was computed from samtools mpileup over callable sites. For each sample the mismatch rate was the number of non-reference bases divided by all called bases at callable sites. Group distributions were compared between the lab-colony and each field group (A, B and Pool, see results) with the Mann–Whitney U test.

### 4.11 Genetic diversity and demography

Per-population nucleotide diversity was estimated both over callable polymorphic sites and over the complete uniquely mappable expressed exon space (41,167,070 bp; π = Σ2p(1−p)·n/(n−1)) to provide absolute values comparable to the literature. Watterson’s estimator was computed over the same space as *θ_W_* = S/(a₁·L), where a₁ = Σ\_{i=1}^{n−1} 1/i, L = 41,167,070 bp and S is the number of segregating sites within each population. Effective population sizes were obtained by three estimators: i) LD-based inference integrating recombination history [33,34], which requires no mutation-rate assumption; ii) π-based estimation (Ne = π/4μ for diploids); iii) and *θ_W_*-based estimation (Ne = *θ_W_*/4μ). Because no germline mutation rate has been measured in *R. microplus*, the latter two were evaluated using μ = 2.56 × 10⁻⁹, obtained by converting the divergence-based *Ixodes* neutral substitution rate of 7.68 × 10⁻⁹ substitutions per site per year [35] with a generation time of three generations per year, assumed for both the field population and the lab-colony. Generation times were used only to express the 50-year maintenance period as generations of drift (≈ 150 in both the lab-colony and the field population). Linkage disequilibrium decay was characterized as mean r² against physical distance, reporting the half-decay distance per population [33].

### 4.12 Functional annotation and coding-selection scans

Variant consequences were annotated with snpEff v5.4c [36] and protein domains with InterProScan v5.77-108.0 [37] searched against ten public domain databases (including Pfam, PANTHER, SUPERFAMILY, Gene3D and SMART). Nonsynonymous-to-synonymous skew (pN/pS) was tested per gene with Fisher’s exact test for genes carrying dN + dS ≥ 3 counts, corrected across the 3,566 testable genes by Benjamini–Hochberg [30,38]. GO enrichment compared annotated significant genes against annotated backgrounds via Fisher’s exact test with BH correction. Empirical permutation p-values for F_ST_ sites were assessed against uniformity with Kolmogorov–Smirnov tests. Protein–protein interactions among doubly-supported genes (see results) were retrieved from STRING v11 using *Ixodes scapularis* as query organism, with reciprocal BLAST against the BIME annotation confirming every gene-ID mapping [39].

### 4.13 Detoxification and vaccine candidates

Detoxification families were obtained by InterProScan Pfam annotation [37]. The full BIME proteome was first annotated, where 90% of the proteins carried at least one domain. Detoxification and resistance genes were consolidated into a panel of 1,690 genes, selecting 135 FTS-assayable genes, of which, 33 were significant. The panel comprised of 39 families with at least one annotated member in the BIME genome, grouped by function (assayable/genome): Phase I metabolism: cytochrome P450 (2/130), P450 reductase (2/9), flavin monooxygenase (1/17), carboxylesterase/CCE (0/84), epoxide hydrolase (0/2), aldo-keto reductase (0/10), short-chain dehydrogenase/reductase (8/113), esterase/lipase (4/92) and amine oxidase (0/14); Phase II conjugation: glutathione S-transferase (9/50), sulfotransferase (0/8), N-acetyltransferase (0/6), glutathione peroxidase (1/4) and catechol O-methyltransferase (1/10); Phase III efflux: ABC transporter (30/189) and major facilitator superfamily (13/274); target sites: VGSC (0/9), glutamate-gated chloride channel (0/4), octopamine/tyramine receptor (0/4), ryanodine receptor (0/1), chitin synthase (0/2) and cytochrome b (0/3); penetration/cuticle: chitinase GH18 (1/43), chitin-binding/peritrophin (12/140) and prophenoloxidase (2/5); redox/stress: catalase (1/2), haem peroxidase (1/11), superoxide dismutase (2/19), peroxiredoxin (9/26), thioredoxin (2/27), heat-shock protein (2/11) and glutathione reductase (0/1); detox regulation: CncC/Nrf2 (7/30), Keap1 (12/94), nuclear receptor HR96 (3/24) and aryl hydrocarbon receptor (1/3); immune/adhesion: immunoglobulin-like (9/196), defensin (0/4) and Kunitz/BmTI protease inhibitor (0/19).

Enrichment of families was tested by a callable-site–matched permutation procedure (10,000 draws, stratifying assayable genes into callable-site deciles). Population differentiation of families was assessed with the Cochran–Mantel–Haenszel test stratified by site, using a label-permutation null (1,000 permutations). Per-family RNA-editing burden was compared against the genomic background by Mann–Whitney U, and within-population constraint was quantified as pooled pN/pS, where non-synonimous and synonymous variant counts were summed per family and compared with the genome-wide ratio by Fisher’s exact test with family-wise Benjamini–Hochberg correction.

In addition, the 14 vaccine-antigen panel sequences reported by Busch et al. (2025), consisting of AQP1, AQP2, Bm86, chitinase 1, cytochrome oxidase III (COX3), GST, MP4 metalloprotease, RmS-1/RmS-5/RmS-11 serpins, subolesin, VDAC, vitellogenin receptor and voraxin, were mapped to BIME by BLASTn (e-value < 10⁻²⁰) and assigned to gene models through the RefSeq annotation. Mitochondrial COX3 was excluded from the analysis, voraxin showed no gene model, and the vitellogenin receptor showed no recoverable ortholog (best hit 73% identity over 118 bp). Nine antigens were therefore retained, on which we quantified variants, editing sites, per-gene F_ST_, over merged exons, comparing populations across genes. Editing levels per sample were quantified at all detoxification and antigen editing sites and compared similarly across genes meeting minimum-depth criteria (alternatively aligned reads / depth; MAPQ ≥ 30, base quality ≥ 25, depth ≥ 8).

### 4.14 Data Availability

All code used for the analysis is available at https://github.com/sebamiles/RmicroplusSNPs. Raw RNA-seq reads are deposited in the NCBI Sequence Read Archive under BioProject PRJNA1572537 (runs SRR42134193– SRR42134171). The reference assemblies used are publicly available under RefSeq accessions GCF_043290135.1 and GCF_013339725.1.

## Acknowledgements

The authors gratefully acknowledge the farm owners and veterinary practitioners for providing access to their facilities and animals, which made the field sampling possible. We are also indebted to the field and laboratory technical staff for their dedicated assistance and expert support throughout the course of this research.

## Ethical Statement

All procedures involving animal handling and tick collection were conducted in strict accordance with national ethical guidelines for animal welfare. The study protocols were formally reviewed and approved by the Institutional Animal Care and Use Committees (Comisión de Ética en el Uso de Animales, CEUA) of the *Instituto Nacional de Investigación Agropecuaria* (INIA) and CENUR *Litoral Norte*, Universidad de la República (UdelaR), Uruguay. Specifically, the maintenance and sampling of the Mozo strain were authorized by CEUA-INIA under protocol No. INIA.EXP.2023.22 (project title: “*In vitro* and *in vivo* rearing and maintenance of a reference strain of the tick *Rhipicephalus* (*Boophilus*) *microplus* (Mozo Strain)”). Field sample collections were approved by the CEUA of CENUR Litoral Norte under protocol No. 03/2024 (Exp. No. 311170-000077-24; Resolution No. 20, June 20, 2024) corresponding to the project “Diagnosis of vector-borne hemoparasites in cattle and genetic characterization of *R. microplus* in Uruguay”.

## Conflict interest I

The authors declare no conflict of interest.

